# EvidAOP: a web-based tool for evidence assembly and weight-of-evidence assessment in adverse outcome pathway development

**DOI:** 10.64898/2026.12.20.774800

**Authors:** Li Xie, Knut Erik Tollefsen

## Abstract

Adverse outcome pathway (AOP) development draws on evidence from multiple studies to define biological events and causal relationships. EvidAOP is a web-based workspace that connects pathway definition, curated PubMed queries, abstract prioritization and screening, full-text extraction, and weight-of-evidence (WoE) reporting. Separate key event (KE) and key event relationship (KER) workflows preserve event relevance and criterion-specific causal-support assessments. In an AOP360 demonstration, event exports contained 16,479 unique publications, including 7,732 screening-positive records, and relationship exports contained 2,060 publications, including 884 with at least one positive support call. Forty PDF-event full-text assessments yielded 23 Yes and 17 Partial relevance calls, with methods, endpoints, references and source locations recorded throughout. KER full-text screening covered 55 paper–relationship–criterion assignments across 11 completed top-five recommendation streams; KER2 QU was not run because abstract screening yielded no recommended papers. Report-bibliography comparison recovered 16 of 24 event-reference PMIDs and 20 of 30 relationship-reference PMIDs among screening-positive records. These measures describe citation recovery and exported evidence organization rather than independently validated accuracy. EvidAOP preserves reasons, context and source provenance for expert inspection and preparation of AOP-Wiki event and relationship content. Expert review of the final workbook determines how the assembled evidence informs AOP reporting.

## 1. Introduction

Adverse outcome pathways (AOPs) organize evidence describing how a molecular initiating event (MIE) may causally lead to an adverse outcome (AO) through measurable key events (KEs) and directed relationships between them (KERs) (Ankley et al., 2010). This structure allows each event and proposed causal link to be assessed separately. Evidence that one KE changes does not, by itself, establish that the change causes the next KE to occur. This distinction guides both the literature search and the interpretation of each retrieved source. OECD guidance documents describe how AOP knowledge can inform integrated approaches to testing and assessment (IATA) by linking alternative methods to the biological processes they measure (OECD, 2017). These approaches can support hazard and risk assessment, prioritization, and decisions about additional data needs. They may also reduce reliance on animal testing when non-animal methods are suitable for the decision. Their use depends on the strength of the pathway evidence and its relevance to the taxa and conditions under assessment.

A weight-of-evidence (WoE) assessment considers biological plausibility (BP) and empirical evidence (EE) for each KER, together with essentiality (ESS) for the KEs in the pathway using adapted Bradford-Hill considerations (Becker et al., 2015). BP asks whether a credible mechanism connects the upstream and downstream events. EE examines whether observations follow the proposed direction of the relationship, including concordance in dose, timing, and incidence. ESS asks whether preventing or modifying a KE alters subsequent events or the outcome. A study may inform one criterion while leaving the others unresolved. A reported change in a KE therefore cannot automatically be treated as support for a specific KER. The AOP Developers’ Handbook also treats quantitative understanding as information needed to predict downstream change (AOP-Wiki, 2026). Applying these criteria in a literature review requires several linked steps. AOP event names can be broad, while studies use alternative terminology describing specific biomarkers, assays, phenotypes, tissues, or life stages without using pathway terminology. Search terms should connect the language used to describe observations to the KE or KER under evaluation. During review, important links can be lost: search queries may become separated from their curated term sets, screening decisions from the KE or KER assessed, full-text excerpts from their source locations, and WoE ratings from the KER they support. One article may support several KEs or KERs, and its relevance may vary with stressor, taxon, species, life stage, sex, endpoint, or experimental design. Once these links are lost, reconstructing the assessment becomes difficult.

Several resources have been developed to address individual parts of this process. AOP-Wiki records events, relationships, supporting references, and evidence assessments for pathway curation (Martens et al., 2022). AOP-helpFinder identifies stressor-event associations in the literature (Jornod et al., 2022), and its later version adds event-event searches and a prioritization score for WoE assessment (Jaylet et al., 2023). ASReview uses active learning to prioritize records for systematic-review screening. As a reviewer labels records as relevant or irrelevant, the software uses those decisions to identify and present other potentially relevant records for review (van de Schoot et al., 2021). These resources focus on pathway representation, discovery of candidate associations, or record prioritization. A mined association or prioritized abstract remains a candidate source whose relevance must be checked against the intended KE or KER before it informs a WoE judgment. AOP evidence review also requires the connections among pathway targets, search vocabulary, decisions on whether retrieved records are relevant to a KE or KER, excerpts from the source articles, and criterion-specific WoE fields to remain visible.

Large language models (LLMs) can support literature reviews and can specifically assist with title and abstract screening as well as extraction of text, images and tabulated information from full text sources. Retrieval-augmented generation (RAG) supplies relevant excerpts from retrieved documents as context for the language model, alongside the knowledge encoded during model training (Lewis et al., 2020). A model label or summary nevertheless remains an interpretation, even when the retrieved passage is relevant, and must be traceable to the source study. Source-linked outputs allow individual decisions to be examined by subject-matter experts, and such tools must be evaluated within their intended evidence-synthesis workflow (Marshall and Wallace, 2019). Extraction reliability can vary between categorical and quantitative information, making source checks important for numerical observations (Gougherty and Clipp, 2024).

Existing tools support different stages of evidence review. The web application EvidAOP links pathway definition and curated terms with PubMed retrieval, separate KE and KER screening, full-text extraction, and criterion-specific WoE outputs. Queries, model decisions, and source locations remain connected to their target event or relationship. This paper describes the architecture and review workflow and examines their application to the OECD-endorsed AOP360, which links chitin synthase 1 inhibition to increased mortality in arthropods (Schmid et al., 2021, 2022). Here, the demonstration follows the four events and three relationships through abstract screening, event- and relationship-focused full-text review, and report-citation recovery. The central question is how these connected records support preparation and expert review of AOP evidence.

## 2. Materials and Methods

### 2.1. EvidAOP platform

#### 2.1.1. Application structure and deployment record

EvidAOP Web has a React, TypeScript, and Vite frontend and a Python FastAPI backend. The backend stores pathway objects, retrieved literature records, extracted PDF text, evidence rows, and weight-of-evidence (WoE) summaries in SQLite. Uploaded PDFs remain in backend file storage. The browser provides the workspace, while the backend handles query construction, data persistence, and language-model calls. The application can run locally or through a hosted deployment. Users select a model provider and supply their own API key for model-assisted tasks; provider charges may apply to the account associated with the key. The interface supports Anthropic, OpenAI, DeepSeek, and Gemini. In the inspected implementation, provider requests pass through the backend, and API keys remain in process memory rather than the project database. Text submitted to a provider leaves the local application, and its handling and retention depend on the provider and account settings. Projects and evidence can be exported as JSON, target-specific CSV files, and a WoE workbook. Software descriptions were checked against the public interface, API schema and quick-start manual inspected on 8 November 2026, which reported version 0.5.0 (EvidAOP, 2026), and the local source inspected on 20 November 2026. These inspections establish the described capabilities; they do not retrospectively identify the build used for each supplied export. The project archive therefore distinguishes software inspection records from model-run provenance.

#### 2.1.2. Model access and reproducibility

Users supply an API key and select a model from the corresponding provider. EvidAOP exposes prompt-editing and retrieval settings and records token use and run counts when available. DeepSeek 4.1 Flash was used for the reported LLM-assisted screening. The supplied CSVs do not contain the exact API model identifier or execution timestamps; these run details should be retained with the project archive. Reproducibility requires the project JSON, actual prompt payloads, model identifier, generation settings and run dates. The inspected API schema gives retrieval defaults of 220 words per chunk, 40-word overlap and six retrieved chunks per criterion. Exported retrieval labels were retained rather than assuming those defaults were used. The MIE full-text records report lexical-only retrieval; KE1, KE2 and AO report semantic retrieval using deepseek-embedding plus local lexical retrieval. An embedding label does not identify the generative model. Default screening prompts, prompt assembly and result-normalization code were inspected in the local EvidAOP source on 20 November 2026 and archived with file hashes. User overrides and historical prompt versions require the original run records.

#### 2.1.3. Copyright and use of commercial LLM services with PDFs

Full-text review in EvidAOP sends passages from user-supplied PDFs to a commercial LLM service through the user’s own API key. EvidAOP does not supply, host or redistribute publications. Users obtain PDFs through journal, institutional or open-access routes for which they hold lawful access, and the original files are stored separately from the project JSON. Only the passages retrieved for a given criterion, not the whole article, are included in the prompt sent to the model provider. Evidence rows retain excerpts together with source-document name, page and chunk identifier so that each statement can be checked against the original. Users are responsible for confirming that their licence or subscription terms, and applicable copyright and text-and-data-mining provisions, permit computational analysis of each PDF and its transmission to a third-party provider. They should also check the provider’s terms on data retention and on whether submitted content is used for model training. Open-access articles under licences that permit reuse can be processed with fewer restrictions, but attribution requirements still apply. Exported workbooks and project files should contain bibliographic identifiers and brief excerpts for verification and should not be used to redistribute full texts. Publisher terms differ and may change, so the records of which PDFs were processed, from which source and under which licence should be kept with the project archive.

### 2.2. Evidence-assembly workflow

The workflow separates pathway definition, search-term and taxon curation, and PubMed query construction and review before retrieval (Figure 1). An AOP can be imported from AOP-Wiki or entered manually, with MIEs, KEs, AOs and directed KERs retained as review targets. Retrieved records enter separate KE and KER abstract-screening workflows. Relevant KE records feed event-focused full-text review. KER records feed independent BP, EE, ESS and QU recommendation lists, PDF assignments and focused full-text assessments. Criterion evidence is then integrated into KER-level WoE summaries and a reporting workbook. Expert review precedes preparation of AOP-Wiki content and AOP reporting. Table 1 summarizes the activities and outputs across these stages.

**Figure 1.**
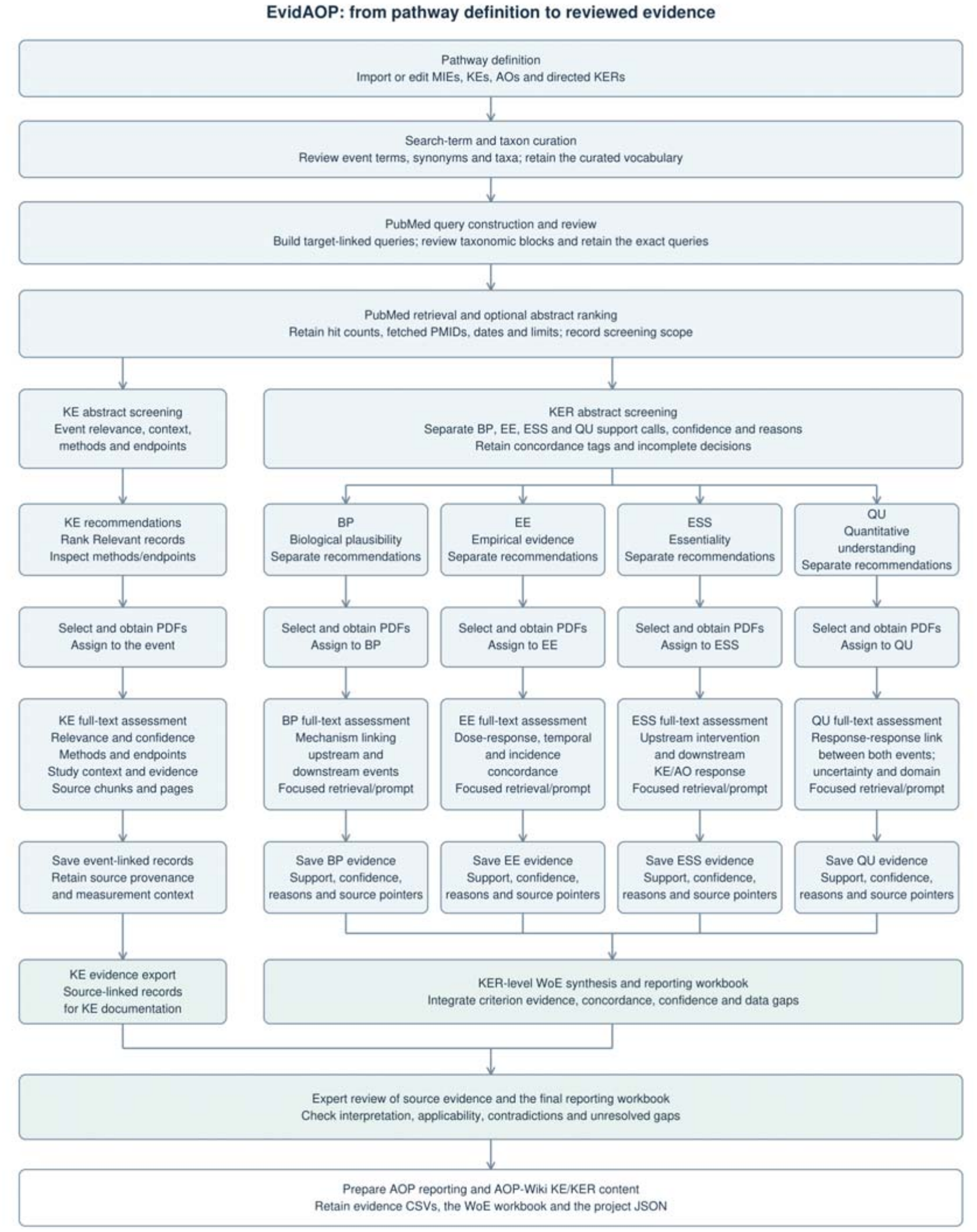
EvidAOP workflow for assembling and reviewing AOP evidence. Pathway setup and PubMed retrieval feed separate KE and KER review workflows. KER recommendations, PDF assignments and focused assessments are separated into BP, EE, ESS and QU streams before WoE synthesis. Source-linked outputs support expert workbook review and AOP reporting. The diagram shows the inspected software workflow; historical run configurations remain unverified.

**Table 1.**
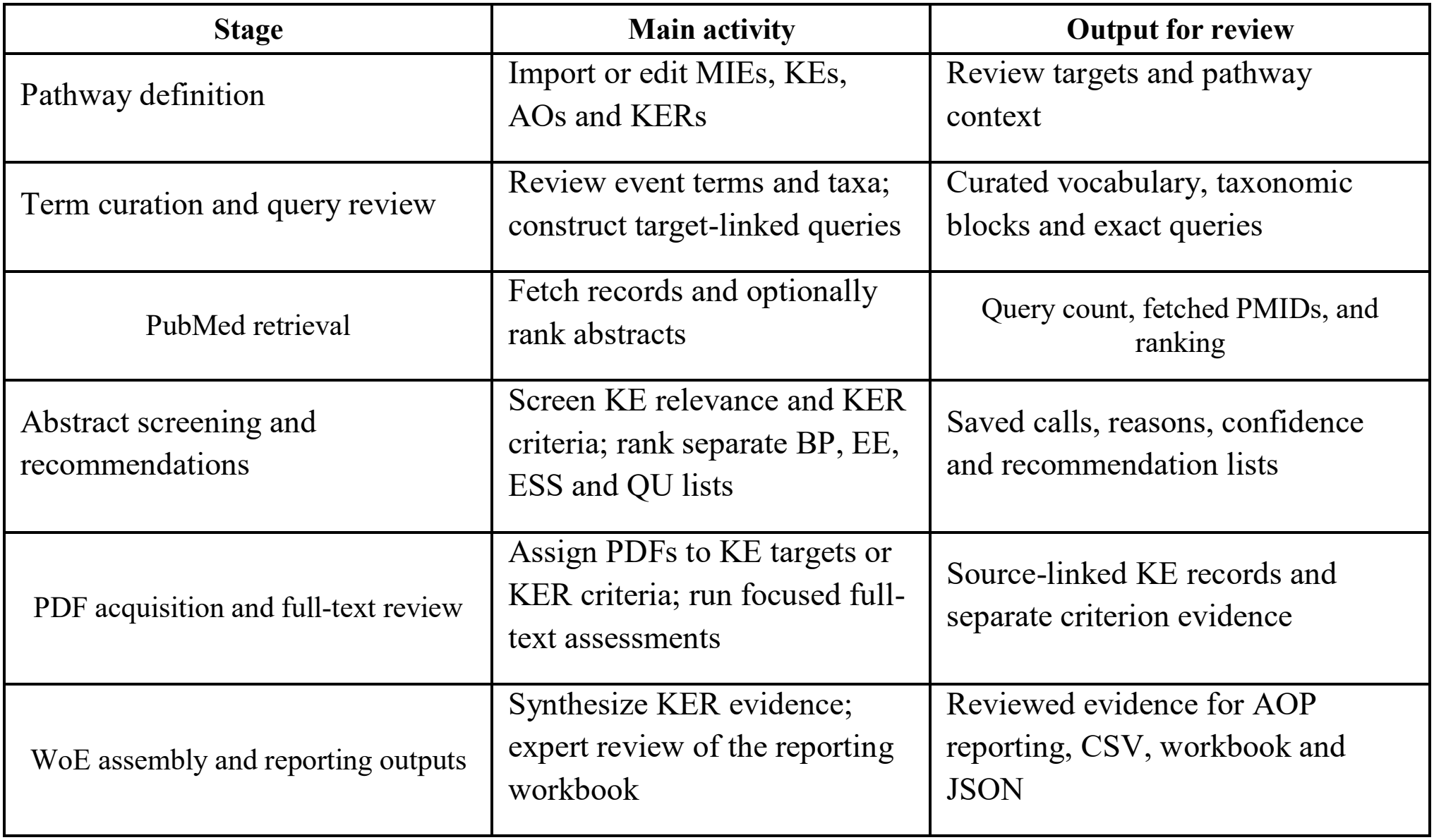
EvidAOP workflow stages, review activities, and inspectable outputs.

#### 2.2.1. Pathway definition and search vocabulary

Search vocabulary is developed for each selected pathway target. Candidate terms can be entered manually, suggested locally, or generated by a selected LLM. These terms may include synonyms, biomarkers, assays, and phenotypes likely to appear in titles and abstracts even when a study does not use AOP terminology. Users can select, edit, add, or remove candidates before building a PubMed query. The final retained list, rather than the uncurated suggestions, defines the vocabulary used for retrieval. The term CSV preserves event links and can merge with or replace an existing term set. The reviewed terms and taxonomic block are retained with the query for subsequent inspection.

#### 2.2.2. PubMed queries and retrieval

Target-linked queries are constructed separately for KE and KER searches. Query previews and record counts can be inspected before retrieval, with optional year and custom-query filters. Each query is stored with its target and final terms so that the retrieval can be reconstructed. KE queries combine retained event terms; KER queries combine upstream and downstream event blocks. Reviewers can edit the displayed query before counting or retrieving records. An optional taxa/species assistant combines reviewed LLM suggestions with manually entered terms. Ordinary taxonomic terms use title-and-abstract fields ([tiab]), while confirmed MeSH headings use [mh]. The reviewed taxonomic block can be applied using AND, OR, or NOT. Reapplying it replaces the managed block, which is preserved when the event query is generated. For each search, the archive will retain the exact query, date, date limits, sorting method, requested record limit, total hit count, and retrieved PubMed identifiers (PMIDs). Hit counts and stored records will be reported separately. Primary searches will request all available records, with service caps, incomplete batches, and retrieval failures documented explicitly. The search snapshot excludes records indexed after its search date. Search documentation follows the relevant PRISMA-S reporting principles (Rethlefsen et al., 2021).

#### 2.2.3. Abstract ranking and separate screening tasks

Retrieval-augmented generation (RAG) supplies retrieved passages (excerpts from source documents) as context for LLM generation (Lewis et al., 2020). EvidAOP also provides optional retrieval-based abstract prioritization, labelled RAG prescreen in the interface. It ranks fetched abstracts against the selected target through semantic retrieval where available and a lexical fallback otherwise. This ranking organizes the screening queue but does not assign biological relevance or criterion support. The PubMed fetch limit, ranking prefilter, and scope selected for LLM screening are separate controls. The updated KE exports contain completed relevance decisions for all records. KE2 retains Pending ranking-priority labels and zero ranking scores despite completed screening calls. Ranking status and saved relevance decisions are therefore summarized independently. The original filter settings and execution history require the project record.

KE screening evaluates event relevance and records available study context, methods, and endpoints. KER screening assesses biological plausibility (BP), empirical evidence (EE), essentiality (ESS), and quantitative understanding (QU). The inspected manual specifies the title and up to 3,000 abstract characters as input per paper. Support decisions and confidence labels are stored separately. Support-positive calls receive High, Moderate, or Low confidence, while insufficient information remains explicit. Screening summaries and drill-down tables support inspection by target and evidence category. The current EE prompt permits Yes for measured evidence concerning at least one listed event or the relationship. An EE-positive abstract therefore identifies candidate evidence without necessarily establishing paired-event concordance. Dose-response (DR), temporal concordance (TC) and incidence concordance (IC) tags are separate annotations; TC requires a temporal relationship between target events rather than study duration alone. QU support requires a quantitative connection between both target events. Single-event LCx, ECx, ICx, and threshold values remain potential quantitative signals with Unclear relationship-level QU support. Duration and temporal ordering inform empirical review and enter QU only when they quantitatively connect the target events.

Essentiality screening requires a specific upstream intervention and a measured downstream KE/AO response or credible proxy. A suitable test that contradicts the proposed relationship is recorded as No. Single-event observations, nonspecific exposure, ambiguous downstream endpoints, and insufficient information are recorded as Unclear. During synthesis, Not assessed denotes the absence of a suitable intervention study. Interpretation will follow the Handbook distinction between KE essentiality and evidence supporting individual KERs (AOP-Wiki, 2026). Confidence in a model’s call remains separate from the support decision and overall pathway confidence. Pending denotes an absent saved KE relevance decision, not uncertain biological relevance. KER Unclear can reflect insufficient abstract information, missing criterion output, or essentiality validation that rejects an incomplete intervention-response record. Missing or failed outputs can also display as Unclear during export. Support-positive High/Moderate/Low confidence is distinct from Unclear support. Exported labels were preserved, with missing rationales flagged for review. The current QU prompt reserves No for an adequate comparison that contradicts quantitative prediction; exported No calls based only on absent information were flagged as discrepancies rather than automatically recoded.

#### 2.2.4. Recommendations and full-text selection

Full-text Recommendations ranks saved screening records without another LLM call. KE lists contain Relevant records and use available method and endpoint information. KER lists rank BP, EE, ESS, and QU candidates independently. QU recommendations may include Supported, Potential, and Contradictory candidates with saved quantitative signals, while visualization counts retain the stricter QU-support definition. Recommendation rank guides selection for full-text review; it does not establish a final evidence rating. The available KE full-text exports contain ten PDF-event assessments per target. Their equal counts alone do not establish recommendation rank, the acquisition cutoff, or completeness of full-text selection. These are reported as the supplied selected records; unavailable PDFs, substitutions and the original selection procedure require the acquisition log. Repeated PDFs retain each event assignment. Users obtain PDFs from journal, institutional or open-access sources before upload. The report-bibliography comparator is defined independently of these ten-record export sizes.

#### 2.2.5. Focused full-text evidence extraction

Full-text review begins with articles selected after inspection of the abstract-screening results. Users obtain PDFs through journal, institutional, or open-access sources and upload them to EvidAOP. The application extracts the text, divides it into page-aware chunks, and retrieves passages for the selected KE or KER and its evidence criteria. Chunk length, overlap, and retrieval depth are configurable project settings that are independent of the PubMed fetch limit and abstract-screening scope. Evidence rows store the source-document name, chunk identifier, page, excerpt, and reference information, allowing each statement to be checked at its location in the PDF. Retrieved PDF passages provide context for the full-text extraction task, which requests the target-linked evidence fields rather than relying only on the model’s stored knowledge (Lewis et al., 2020). For KER review, users assign each PDF to one or more criteria: BP, EE, ESS and QU. Each selected criterion uses its own retrieval context and focused prompt, and saves criterion-tagged evidence under the target KER. BP assesses the mechanistic connection; EE assesses empirical observations and concordance; ESS assesses upstream intervention and downstream response; QU assesses quantitative relationships linking both events. The Extract all assigned criteria control runs separate PDF-criterion assessments for the assigned combinations. These branches represent distinct assessments and do not imply concurrent execution. One PDF can contribute to several criteria while retaining its source identity.

Retrieval configuration records the embedding mode and model, chunk length, overlap, and number of passages retrieved per criterion, together with separate KE and KER full-text retrieval switches. Settings are saved with the project and included in project exports. Abstract-ranking settings are documented separately from full-text passage retrieval. Extraction defaults to the selected event or KER. The all-target option assesses each event or relationship separately and stores results under the matching target. The available CSVs identify the assessed event but do not establish which scope selector was used. Full-text workload is therefore reported as PDF-event assessments. Filename overlap is reported separately and does not establish unique publication identity. Reviewers inspect parsed text before extraction and source chunks and pages afterward. The archive will retain each PDF, bibliographic identity, target, criterion, retrieved passages where available, source-location fields, and model response. ESS records include the intervention, upstream event, downstream endpoint, result, and Direct, Indirect, Contradictory, or Insufficient evidence basis. Empirical concordance tags remain separate from QU information. Parsing failures and missing outputs will be recorded as processing outcomes, with reruns governed by a documented procedure. KE full-text extraction records event relevance as Yes, Partial, or No, together with confidence, the measured endpoint, and biological context. For KERs, relationship relevance is recorded before the evidence criteria are assessed. Yes means that the KER or its specific events are directly measured or manipulated. Partial denotes indirect or incomplete relevance, and No means that the article does not inform the relationship. Each article receives a separate record for every KER assessed, including a No record when no relationship evidence is identified.

KER full-text evidence is organized into separate BP, EE, ESS and QU blocks. A focused assessment populates its selected criterion block; combined records in the supplied exports can contain several blocks. Each block includes a saved support flag, a High, Moderate, Low or Unclear confidence label, a criterion-specific reason and the applicable events. BP captures mechanistic or causal evidence. EE captures measured qualitative or quantitative evidence and retains DR, TC and IC codes. ESS requires evidence that blocking or modifying an upstream event prevents or changes a downstream event or outcome. QU captures evidence that a measured upstream change can predict a downstream response. Its detail fields record response-response information, time scale, uncertainty or precision, modifiers and applicability domain. High QU confidence requires a quantitative or predictive relationship with uncertainty and domain or modifier information. Moderate confidence indicates quantitative evidence with incomplete uncertainty or domain information, while Low confidence indicates narrow or semi-quantitative evidence (AOP-Wiki, 2026).

Concordance is stored as structured evidence rather than inferred from the overall EE label. For paired upstream and downstream events, the record stores measured values or directions and classifies co-occurrence in the expected direction as Yes, Partial, No, or not reported. DR describes relative dose or concentration-response behavior, TC the expected temporal order, and IC relative incidence or severity. These codes apply to evidence reported between the paired events. A dose response for one KE alone does not establish KER concordance (AOP-Wiki, 2026). Evidence excerpts, page-aware source chunks, quantitative details, contradictions, taxa, life stage, stressor, method, and endpoint remain linked to the criterion calls.

For event-focused summaries, the saved relevance and confidence fields were counted without reclassification. Evidence-type tags were parsed from list-form or comma-delimited fields and counted once per PDF-event record; tags could co-occur. Field coverage counted populated values excluding blank, NR/N/R, not reported, unknown, none, not applicable, NA/N/A and empty-list markers. Populated method, endpoint, reference, chunk and page fields show what information was saved; their presence does not verify extraction correctness.

#### 2.2.6. WoE synthesis and expert review

Saved KER evidence rows are synthesized into criterion-specific WoE summaries across the project. Following the AOP Developers’ Handbook, the structure keeps KER BP, EE, and QU separate from KE essentiality while retaining ESS observations beside the relationship under review (AOP-Wiki, 2026). The exported workbook contains eight sheets: Title, WoE Summary, BioPlau, Essentiality, Empirical, QuantUnderstand, Concordance, and Raw. WoE Summary retains qualitative criterion ratings and essentiality statuses; the current export includes Unclear and Not assessed for essentiality. The criterion sheets store support, confidence, reasons, and criterion-specific details, while Raw contains the complete source-linked extraction. Target-specific CSV and project JSON files provide additional record-level exports. BP, EE, ESS, and QU remain separate fields. Expert QA/QC is applied to the final reporting workbook before it supports AOP documentation. The review examines source support, consistency across studies, experimental context and contradictory evidence, using the criterion sheets and Raw source records. Target-specific screening and full-text CSV exports and the project JSON provide complementary records. Clearing one criterion’s extraction preserves its PDFs and other criterion outputs; clearing WoE summaries preserves the underlying evidence. Removing a source PDF deletes derived evidence and invalidates affected summaries. Before each rerun, the demonstration will retain an export and record changed inputs so that corrections can be followed through to synthesis.

### 2.3. AOP360 case study

AOP360 comprises MIE inhibition of chitin synthase 1 (event 1522), KE1 decreased cuticular chitin content (1523), KE2 increased premature molting (1524), and AO increased mortality (350). The adjacent relationships are denoted KER1 (MIE to KE1), KER2 (KE1 to KE2) and KER3 (KE2 to AO). The report relationship identifiers 1742-1744 were retained in the citation ledger. Comparisons used the named directed event pairs. The fixed citation comparator was the supplied official OECD report (Schmid et al., 2022), distinct from the related journal report (Schmid et al., 2021). KE2 retained the premature-molting construct. General molting, delayed molting and unsuccessful ecdysis observations require explicit review before being assigned to that event. Seven abstract-screening CSVs, four KE full-text CSVs, three KER full-text CSVs and the final KER evidence workbook supplied the current descriptive analysis. Counts refer to these exports, not to independently verified PubMed query totals. Query strings, execution dates, taxonomic restrictions and model provenance remain to be reconciled with the project archive. The current top-five KER summary was supplied separately from the earlier full-text exports. Each completed criterion stream comprised five paper assessments. The associated workbook was used only to identify listed papers; its outdated screening values were excluded. Recommendation-stream assignments and earlier PDF-relationship records were summarized separately. The KE abstract-screening analysis uses the rerun exports in abstract screening results/new/KE and the supplied updated term file, 360_editable_terms.csv. The retained vocabulary contained 35 terms: seven for MIE, eight for KE1, 14 for KE2 and six for AO. The export marked 18 terms as ai and 17 as manual; these tags record term origin. Exact terms, event links, ordering and source tags are preserved in Supplementary Data S3 and summarized in Supplementary Table S2. KER abstract exports were subsequently updated from abstract screening results/new/KER. The selected full-text examples were not replaced by these abstract-screening reruns. Executed query strings, taxonomic filters, dates and model-run metadata remain to be archived separately.

### 2.4. Report-derived reference set

References were extracted from the bibliographies of the supplied 46-page OECD AOP360 report, with report locations and explicit event/relationship assignments retained. The inventory contained 74 distinct references across 166 bibliography occurrences. Fifty-three references had verified PMIDs; 15 journal references without a verified PMID and six non-journal sources were retained in the inventory but excluded from PMID denominators. Target-specific bibliographies contained 11, 14, 5 and 1 verified PMIDs for MIE, KE1, KE2 and AO, and 15, 9 and 14 for KER1-KER3. References could belong to several targets. The comparator includes primary studies, reviews, methodological and contextual references. No independent primary-evidence eligibility assessment or criterion-specific gold-standard labels were available. Bibliography membership was therefore used as a citation-recovery benchmark. Primary-evidence eligibility and expert evidence annotation remain separate from this bibliographic comparison. The supplied PDF, reference inventory, verified PMID lists and source fingerprints were archived.

### 2.5. Reference-level comparison

Report-cited PMIDs were matched to all fetched records present in the exports and then to screening-positive subsets. KE positivity required Relevant for an event; KER positivity required Yes for at least one of BP, EE, ESS or QU. Unclear and Pending were retained in the record-level data. Criterion-aligned benchmark recovery was not calculated because the report bibliographies do not supply adjudicated criterion labels. Two comparison levels were kept separate. The target-specific analysis required a match within the corresponding event or relationship export. The publication-level analysis pooled and deduplicated PMIDs within the KE group and within the KER group, using the corresponding union of target bibliographies. A publication-level match could occur under a different target in the same group. The five disjoint overlap regions were fetched only, positive only, positive and benchmark, fetched benchmark without a positive call, and benchmark absent from the exports. Missing benchmark references were described as absent from these exports, without assigning their absence to a particular retrieval failure.

### 2.6. Planned evidence-level comparison

Independent evidence-level review has not yet been completed. The planned review will compare selected primary sources with the report’s interpretation and the source articles. Before examining model extraction, reviewers will select up to five eligible, full-text-accessible sources per target from the report-derived ledger. Selection will cover distinct report evidence criteria where possible, with ties resolved by first-citation order. The selection ledger will document unavailable sources and replacements. These sources will be processed separately from recommendation-selected sources when necessary, retaining their selection origin in the exports.

Two AOP-experienced reviewers will independently annotate selected source-target records using a common extraction form. They will record the report’s claim and source evidence before seeing the model’s call, then compare their annotations with the saved output. Review will cover target assignment, study context, upstream and downstream observations, effect direction, numerical values and units, intervention details, criterion interpretation, and source-location traceability. Quotations and source pointers will be checked at their cited locations, and information absent from the supplied text will be recorded explicitly. Disagreements will be resolved by discussion, retaining both initial annotations and consensus decisions. Assessment items will be classified as Correct, Partially correct, Incorrect, Not reported by the model, or Not assessable from the available source. Contradictory evidence will retain its direction and experimental context. QU review will distinguish upstream-downstream quantitative connections from isolated toxicity values; ESS review will distinguish specific intervention tests from co-occurrence or nonspecific exposure. Study-level extraction review and expert appraisal of final WoE synthesis will be reported separately. Comparison results will include reviewer identities, the completed annotation form, and departures from the planned procedure.

## 3. Results

### 3.1. EvidAOP workflow

The inspected workflow retains target assignments from pathway definition through screening, full-text assessment and reporting (Fig. 1). Its KER branch separates BP, EE, ESS and QU recommendations, PDF assignments and focused assessments before WoE synthesis. The supplied records cover abstract screening for all seven targets, KE full-text screening for four events, and top-five KER full-text screening in separate criterion streams. These exports retain criterion fields, but do not establish whether the historical runs used separate criterion executions. The current software workflow and the descriptive export results are therefore reported separately.

### 3.2. Setup

AOP360 comprised MIE inhibition of chitin synthase 1 (1522), KE1 decreased cuticular chitin content (1523), KE2 increased premature molting (1524), and AO increased mortality (350). Three directed relationships connected these events in sequence. The supplied vocabulary included CHS1 and CHSA for MIE, chitin content and chitin deposition for KE1, and mortality and survival for AO. KE2 terms combined premature molting and premature ecdysis with broader expressions including molting disruption, molt failure and stuck in exuviae (Supplementary Table S2). These broader terms expanded candidate retrieval; relevance to the specified event was assessed during screening. The term export documents the retained vocabulary, while executed queries and search dates remain separate provenance records. The updated-term KE run contained 17,314 target-specific records, representing 16,479 unique PMIDs after pooling across events. The updated KER exports contained 2,254 assignments and 2,060 unique PMIDs: 408 records for KER1, 416 for KER2 and 1,430 for KER3. Repeated target assignments were retained because one publication could inform several targets. Both abstract-screening analyses use the updated exports; the selected full-text examples remain separate earlier assessments.

### 3.3. Abstract screening

All 17,314 KE assignments had completed relevance decisions, including 8,028 Relevant calls (Fig. 2A). Relevant/exported counts were 877/1,883 for MIE, 453/1,549 for KE1, 1,288/6,781 for KE2 and 5,410/7,101 for AO. Pooling across events identified 7,732 unique publications with at least one Relevant call. No relevance decisions were Pending. All 6,781 KE2 ranking-priority fields were marked Pending with zero ranking scores, although their relevance decisions were complete; ranking status was therefore kept separate from screening status. BP-positive calls numbered 230/408, 129/416 and 283/1,430 for KER1–KER3; corresponding EE-positive calls numbered 215/408, 137/416 and 579/1,430 (Fig. 2B). ESS and QU had 164 and 6 positive assignments, respectively. Pooling across relationships and criteria identified 884 unique publications with at least one Yes call. EE Yes could reflect measurements of either event alone, so these records formed a candidate set for subsequent assessment of the directed relationships. Confidence distributions and concordance tags are shown in Supplementary Figures S1 and S2. The distinction between candidate evidence and relationship support was especially relevant to ESS and QU. These criteria required a specific intervention-response test or a quantitative connection between both events. Twenty-six Unclear QU entries lacked saved rationales. The exports contained 1,028 QU No calls, including rationales stating that no quantitative relationship was reported. The current local prompt assigns missing quantitative information to Unclear. Historical prompts and raw responses were unavailable, so exported labels were retained; these No calls require review before being interpreted as evidence against a relationship.

**Figure 2.**
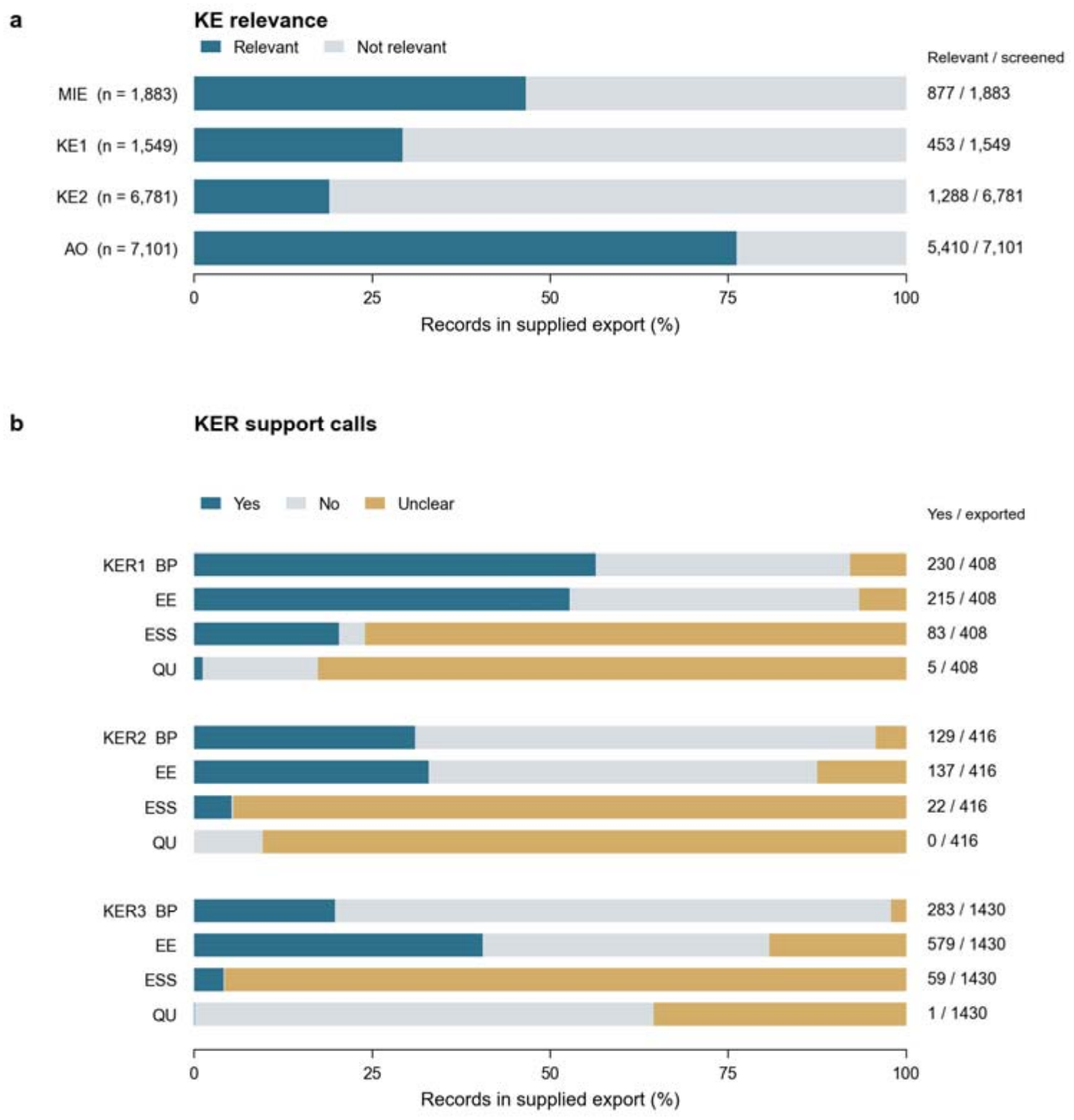
Abstract-screening outputs for AOP360 events and relationships. (A) Updated KE relevance calls; ratios show Relevant/exported counts. KE2 Pending priority labels concern ranking, not screening. (B) Updated KER criterion-support calls (408, 416 and 1,430 records for KER1–KER3). Criteria can co-occur. Confidence and concordance tags are shown in Supplementary Figures S1–S2.

### 3.4. Full-text evidence and WoE

#### 3.4.1. KE full-text screening and evidence coverage

The event-focused exports contained 40 PDF-event assessments, ten per event, spanning 35 distinct PDF filenames. Saved relevance calls comprised 23 Yes and 17 Partial assessments, with no No calls (Fig. 3A). Yes counts were 6/10 for MIE, 6/10 for KE1, 1/10 for KE2 and 10/10 for AO. The predominance of Partial calls for KE2 highlighted the distinction between general molting observations and the specified premature-molting event.

**Figure 3.**
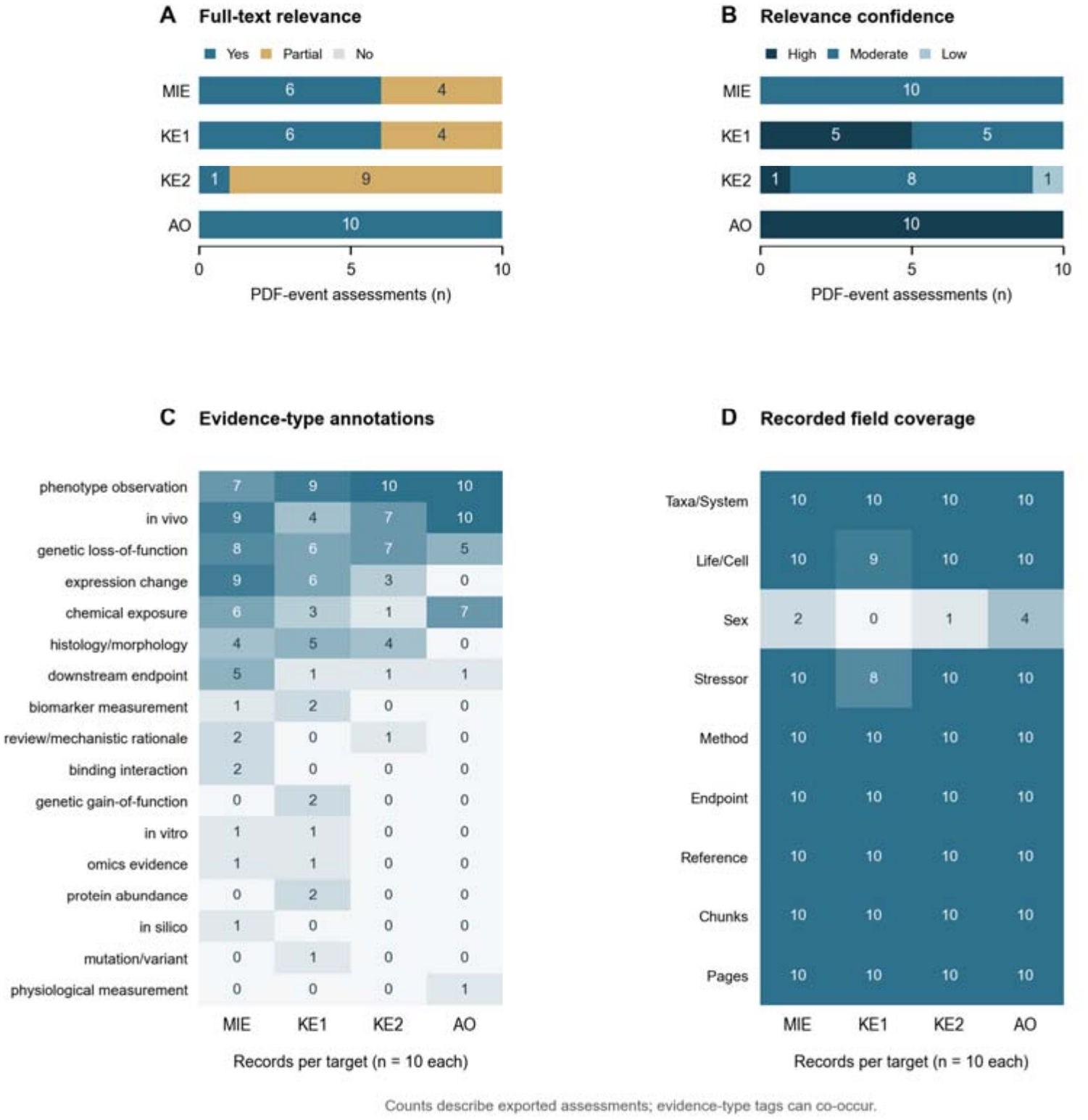
KE full-text screening and structured evidence coverage. Forty PDF–KE assessments, ten per event. (A) Relevance calls. (B) Relevance confidence. (C) Evidence-type annotations, which can co-occur. (D) Populated evidence and source-location fields. Counts describe saved information, not extraction accuracy. The 35 distinct filenames retain their event assignments. This figure concerns KE screening only.

Relevance confidence was High for 16 assessments, Moderate for 23 and Low for one (Fig. 3B). Seventeen evidence-type tags described the records, including phenotype observations, genetic loss-of-function, expression changes and chemical exposures (Fig. 3C). All 40 assessments contained method, endpoint, reference, chunk and page fields; sex information was populated in 7/40 (Fig. 3D). Field coverage describes the information saved for review and does not establish extraction accuracy.

#### 3.4.2. KER full-text screening of top-five recommended papers

The recommendation-selected KER assessment comprised 11 completed criterion streams, each containing five paper assessments, giving 55 paper–KER–criterion assignments (Fig. 4). KER2 QU full-text screening was not performed because no papers were recommended for this criterion following abstract screening. Counts therefore describe repeated assessments within recommendation streams, not 55 independent publications. Supplementary Data S1 lists the associated papers; Supplementary Data S2 provides the current aggregate results. For KER1, Yes/Partial/No counts were 2/3/0 for BP, 1/4/0 for EE, 1/4/0 for ESS and 2/3/0 for QU. For KER2, corresponding counts were 1/3/1 for BP, 1/1/3 for EE and 0/4/1 for ESS. For KER3, counts were 2/3/0 for BP, 1/1/3 for EE, 0/2/3 for ESS and 0/5/0 for QU. The final QU Yes count was inferred as zero from the five Partial assessments and absence of No calls. Pass-matched confidence was Moderate for BP across all three relationships. It was Low for EE throughout, Moderate for KER1 ESS, Unclear for ESS in the two downstream relationships, and Low and Unclear for the completed KER1 and KER3 QU streams, respectively. These values describe the supplied screening passes and are separate from overall KER WoE confidence. Current counts were taken from the new screening summary; outdated screening values in the paper-list workbook were excluded.

**Figure 4.**
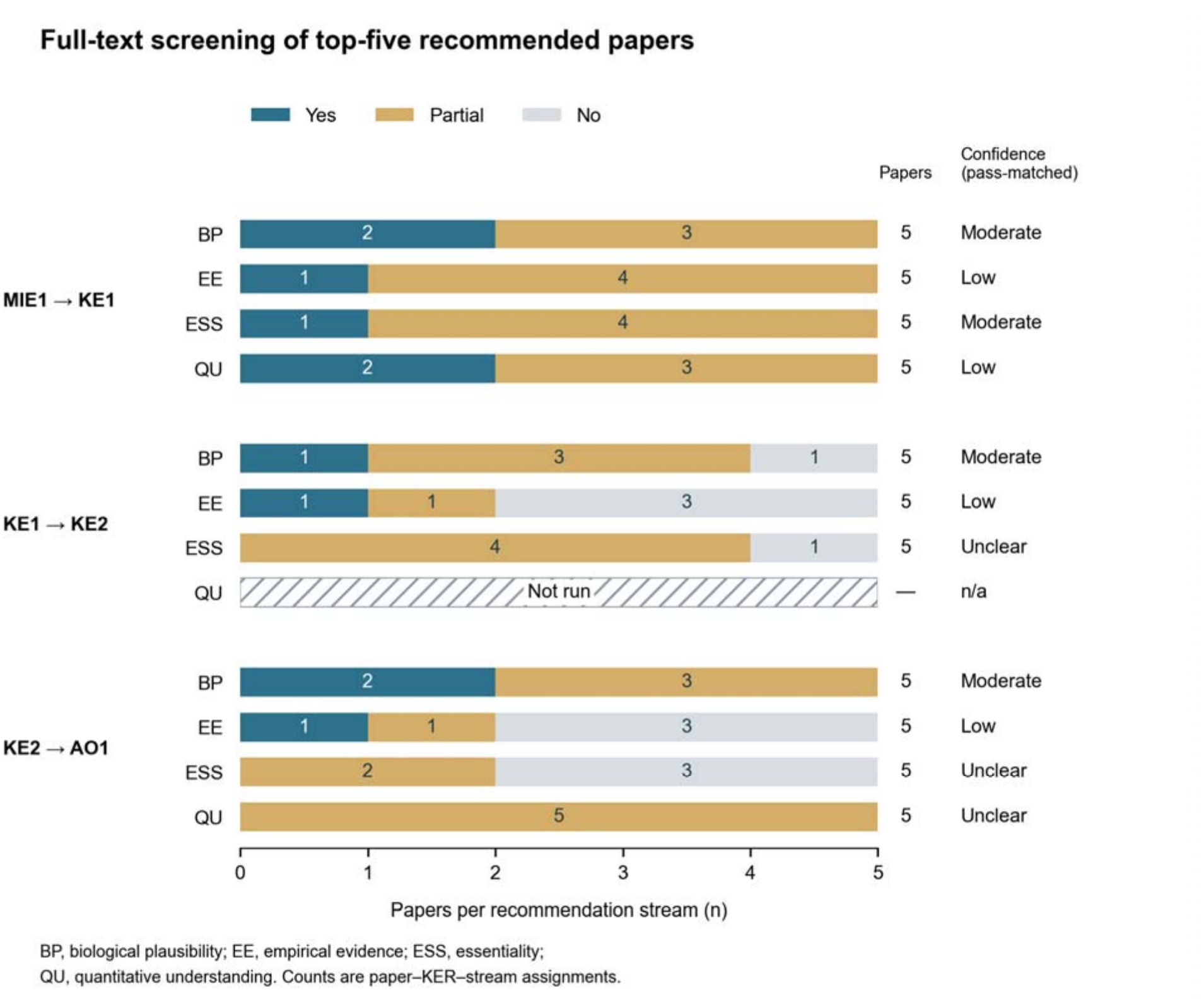
KER full-text screening of top-five recommendation-selected papers. Stacked bars show Yes, Partial and No screening calls for five papers per completed KER–criterion stream. Eleven streams yielded 55 assignments. KER2 QU was not run because abstract screening yielded no recommended papers (hatching). Confidence is pass-matched, not overall KER WoE confidence. The blank KER3 QU Yes cell is treated as zero. Paper identities and counts are provided in Supplementary Data S1–S2.

For comparison, the official AOP360 report assigned High BP, Moderate EE and Low QU to all three relationships (Schmid et al., 2022). It attributed these ratings to established biological mechanisms, supportive intervention studies with limited paired dose-concordance evidence, and the absence of predictive response–response relationships, respectively (Supplementary Table S3). The current top-five outputs provide paper-screening calls and pass-matched confidence, so agreement with these relationship-level ratings was not calculated.

#### 3.4.3. Saved workbook evidence and synthesis

An earlier export contained 28 PDF-relationship records: eight for KER1 and ten each for KER2 and KER3, spanning 17 PDF filenames. Its 28 Raw records matched the CSVs on all 308 compared fields, and the four criterion sheets agreed with Raw. Saved synthesis was available for KER2 and KER3, both with Moderate BP, Low EE, Unclear QU and Low overall confidence. ESS was Unclear for KER2 and Not assessed for KER3; KER1 lacked a synthesis row (Supplementary Fig. S4). These are earlier workbook outputs, not synthesis of the new top-five screening passes. The new pass-matched confidence values were not substituted for these WoE ratings.

### 3.5. Reference-level comparison

The event-bibliography union contained 24 verified PMIDs. Eighteen appeared in the updated KE exports (75.0%), and 16 were screening-positive for at least one event (66.7%; Fig. 5A). Two were fetched without a positive event call and six were absent. Of the 30 relationship-bibliography PMIDs, 20 were fetched and positive for at least one relationship and criterion (66.7%; Fig. 5B); ten were absent. Overall matching allowed a citation to match any target within its KE or KER group.

**Figure 5.**
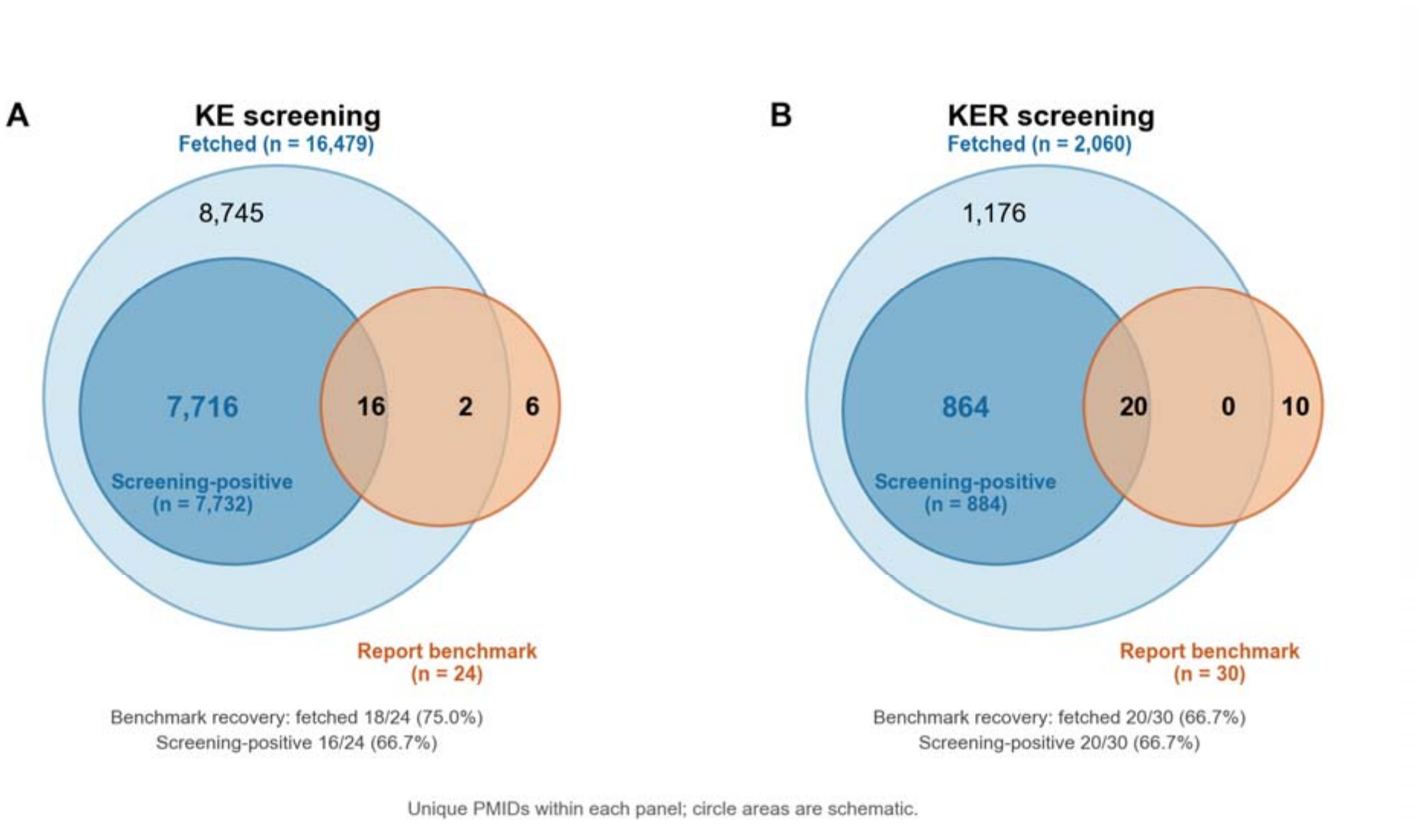
Overall publication overlap between retrieval, positive screening and report-cited references. Unique-PMID overlap among fetched records, screening-positive records and report references for (A) KEs and (B) KERs. Positivity means Relevant for any event or Yes for any KER criterion. Benchmark denominators are 24 KE and 30 KER PMIDs. Matches may occur under different targets within a group; Supplementary Figure S3 requires the same target. Circle areas are schematic.

Requiring the report’s target assignment gave positive-recovery counts of 7/11, 6/14, 0/5 and 0/1 for MIE, KE1, KE2 and AO, and 7/15, 2/9 and 5/14 for KER1–KER3 (Supplementary Fig. S3). One KE1 and two KE2 benchmark references were fetched but screened non-positive under their matching target. One additional KER1 benchmark reference was fetched without a positive criterion call and retained Unclear outputs. Publication recovery within a target group therefore differed from recovery under the report’s exact target assignment.

### 3.6. Evidence-level comparison

The exported records retained criterion reasons, references and source locations for comparison with the report and original articles. CSV-to-workbook agreement documented consistency of the recorded fields, while the missing KER1 synthesis identified an unfinished reporting stage. Independent source-level annotations and expert review of the final workbook remain incomplete. Extraction accuracy and agreement with the report’s evidence interpretation therefore remain unmeasured.

## 4. Discussion

### 4.1. Integrated evidence assembly

This workflow complements resources used at other stages of AOP development. AOP-Wiki structures pathway knowledge, AOP-helpFinder identifies candidate stressor-event and event-event associations, and ASReview prioritizes records through active learning (van de Schoot et al., 2021; Jornod et al., 2022; Martens et al., 2022; Jaylet et al., 2023). EvidAOP retains the review target as literature records become source-linked evidence and WoE summaries. The demonstration documents this continuity; comparative accuracy, workload and completion time require direct evaluation with users.

These fields correspond to the KE Description, How it is Measured or Detected, biological-applicability and reference sections used in AOP-Wiki (AOP-Wiki, 2026). Methods and endpoints can support measurement descriptions, study context can inform applicability, and source pointers locate the evidence for checking proposed statements. The records thus provide material for drafting KE content, although finalized AOP-Wiki text was not evaluated here.

### 4.2. AOP360 case study and comparison

Preparing that content requires matching observations to the event definition. Some MIE Yes rationales described CHS1 expression or genetic perturbation without direct enzyme-inhibition measurements. Such observations can inform biological context, but direct CHS1 inhibition requires additional evidence. Likewise, altered molting frequency does not necessarily measure premature ecdysis. Expert synthesis should distinguish direct measurements from related observations and retain missing taxonomic, life-stage and sex information explicitly. The Yes/Partial distinction helps organize this review without resolving the biological interpretation by itself.

The small AO denominator and the inclusion of contextual and methodological references constrain interpretation of these comparisons. Bibliographic recovery does not estimate sensitivity to an expert-defined set of relevant studies. Missing citations may reflect query scope, the supplied export snapshot or other retrieval choices; query and run records are needed to distinguish these explanations. A recovered citation also requires source-level assessment to determine whether its observations support the report’s interpretation.

The listed papers also illustrate the importance of matching the biological process to the target event. Arakane et al. (2005) distinguished chitin-synthase roles in epidermal cuticle and midgut peritrophic-matrix synthesis in Tribolium castaneum. Dabrunz et al. (2011) examined molting inhibition in Daphnia magna, an outcome that should be distinguished from premature molting. These examples inform source selection and interpretation without assigning current screening decisions to the individual papers (Supplementary Table S1).

### 4.3. From individual studies to WoE

Evidence excerpts, page locations, concordance tags and confidence labels allow these interpretations to be checked against individual passages. Dose-response, temporal and incidence tags require examination of the paired upstream and downstream events. A dose response for one event alone does not establish concordance between KEs (AOP-Wiki, 2026). Similarly, one source may inform several targets without providing independent replication. The workbook’s separate PDF-target records preserve these assignments for review in the Raw and criterion sheets.

The official assessment illustrates why established biological plausibility can coexist with incomplete empirical concordance and limited quantitative understanding (Schmid et al., 2022). CHS1 knockdown studies link reduced chitin with disrupted molts, while chemical-exposure studies document defective cuticle formation and molting-stage mortality (Arakane et al., 2005; Arakawa et al., 2008). These observations support the proposed pathway, but failed ecdysis or death during molting does not independently establish earlier-than-normal molting. Likewise, a percentage change in chitin or an exposure LC50 does not define a response–response relationship between adjacent events. Evidence synthesis should preserve the measured phenotype and distinguish support for individual events from paired measurements supporting a directed relationship. Supplementary Table S3 maps the report’s nine BP, EE and QU decisions to their supporting evidence and gaps.

The KER2 and KER3 syntheses illustrate why numerous BP-positive calls need not produce strong empirical support for the specified premature-molting relationships. The missing KER1 synthesis in the earlier workbook remains a reporting gap; updated synthesis of the new top-five passes requires separate review.

### 4.4. Expert review and future application

Reproducibility requires the vocabulary, queries, targets, screening decisions, prompts, model identifiers, run dates, source identifiers and extracted passages. Search reporting and persistent metadata support reuse (Rethlefsen et al., 2021), with original PDFs stored separately from the project JSON. Although DeepSeek 4.1 Flash was used for screening, the exported retrieval labels describe different retrieval configurations, and exact

API model identifiers and run dates remain to be archived. The selected full-text files also leave source completeness unresolved. Expert review of the final workbook is the next reporting step; Section 2.6 specifies a separate protocol for independent source-level comparison.

Further evaluation should use blinded source-level annotations from biologically distinct AOPs, including positive and negative records. Passage retrieval, field extraction, contradiction handling and criterion decisions should be assessed separately to identify where errors arise. Recall, precision, specificity, calibration and processing failures would characterize reliability, while reviewer time would test the proposed efficiency benefit. A timed user study could assess the complete workflow from query construction to workbook review. The present demonstration provides inspectable records for KE and KER documentation, with final scientific judgments assigned to expert review.

## Supporting information

Supplementary Information for the EvidAOP Manuscript

## Acknowledgements

This work was supported by the European Partnership for the Assessment of Risks from Chemicals (PARC), co-funded by the European Union’s Horizon Europe research and innovation programme under Grant Agreement No. 101057014, and by the Research Council of Norway (Grant No. 342628).

## Use of generative AI

The authors used Claude Code (Sonnet 5) to edit the manuscript, develop scripts for figures and tables, and check references and reproducibility. The authors directed and reviewed the AI-assisted work, checked the outputs against the underlying data, and made all scientific and editorial decisions. They take full responsibility for the content of the manuscript.

## References

Ankley, Gerald T.; Bennett, Richard S.; Erickson, Russell J.; Hoff, Dale J.; Hornung, Michael W.; Johnson, Rodney D. et al. (2010). Adverse outcome pathways: A conceptual framework to support ecotoxicology research and risk assessment. Environmental Toxicology and Chemistry 29(3), 730–741. 10.1002/etc.34

AOP-Wiki (2026). Developers’ Handbook 2.8. Released 12 March 2026. https://aopwiki.org/handbooks/6. Accessed 8 November 2026.

Arakawa, T.; Yukuhiro, F.; Noda, H. (2008). Insecticidal effect of a fungicide containing polyoxin B on the larvae of Bombyx mori (Lepidoptera: Bombycidae), Mamestra brassicae, Mythimna separata, and Spodoptera litura (Lepidoptera: Noctuidae). Applied Entomology and Zoology 43(2), 173–181. 10.1303/aez.2008.173

Arakane, Y.; Muthukrishnan, S.; Kramer, K. J.; Specht, C. A.; Tomoyasu, Y.; Lorenzen, M. D.; Kanost, M.; Beeman, R. W. (2005). The Tribolium chitin synthase genes TcCHS1 and TcCHS2 are specialized for synthesis of epidermal cuticle and midgut peritrophic matrix. Insect Molecular Biology 14(5), 453–463. 10.1111/j.1365-2583.2005.00576.x

Becker, Richard A.; Ankley, Gerald T.; Edwards, Stephen W.; Kennedy, Sean W.; Linkov, Igor; Meek, Bette et al. (2015). Increasing Scientific Confidence in Adverse Outcome Pathways: Application of Tailored Bradford-Hill Considerations for Evaluating Weight of Evidence. Regulatory Toxicology and Pharmacology 72(3), 514–537. 10.1016/j.yrtph.2015.04.004

Dabrunz, A.; Duester, L.; Prasse, C.; Seitz, F.; Rosenfeldt, R.; Schilde, C.; Schaumann, G. E.; Schulz, R. (2011). Biological Surface Coating and Molting Inhibition as Mechanisms of TiO2 Nanoparticle Toxicity in Daphnia magna. PLoS ONE 6(5), e20112. 10.1371/journal.pone.0020112

EvidAOP (2026). EvidAOP Web Quick Start Manual. Version 0.5.0, updated 7 November 2026. https://www.evidaop.com/evidaop_quick_start_manual.pdf. Accessed 8 November 2026.

Gougherty, Andrew V.; Clipp, Hannah L. (2024). Testing the reliability of an AI-based large language model to extract ecological information from the scientific literature. npj Biodiversity 3(1), 13. 10.1038/s44185-024-00043-9

Jaylet, Thomas; Coustillet, Thibaut; Jornod, Florence; Margaritte-Jeannin, Patricia; Audouze, Karine (2023). AOP-helpFinder 2.0: Integration of an event-event searches module. Environment International 177, 108017. 10.1016/j.envint.2023.108017

Jornod, Florence; Jaylet, Thomas; Blaha, Ludek; Sarigiannis, Denis; Tamisier, Luc; Audouze, Karine (2022). AOP-helpFinder webserver: a tool for comprehensive analysis of the literature to support adverse outcome pathways development. Bioinformatics 38(4), 1173–1175. 10.1093/bioinformatics/btab750

Lewis, P. et al. (2020). Retrieval-augmented generation for knowledge-intensive NLP tasks. Advances in Neural Information Processing Systems 33, 9459–9474. 10.48550/arXiv.2005.11401

Marshall, I. J. & Wallace, B. C. (2019). Toward systematic review automation: a practical guide to using machine learning tools in research synthesis. Systematic Reviews 8, 163. 10.1186/s13643-019-1074-9

Martens, Marvin; Evelo, Chris T.; Willighagen, Egon L. (2022). Providing Adverse Outcome Pathways from the AOP-Wiki in a Semantic Web Format to Increase Usability and Accessibility of the Content. Applied In Vitro Toxicology 8(1), 2–13. 10.1089/aivt.2021.0010

OECD (2017). Guidance Document for the Use of Adverse Outcome Pathways in Developing Integrated Approaches to Testing and Assessment (IATA). OECD Series on Testing and Assessment, No. 260. OECD Publishing, Paris. 10.1787/44bb06c1-en

Rethlefsen, Melissa L.; Kirtley, Shona; Waffenschmidt, Siw; Ayala, Ana Patricia; Moher, David; Page, Matthew J. et al. (2021). PRISMA-S: an extension to the PRISMA Statement for Reporting Literature Searches in Systematic Reviews. Systematic Reviews 10(1), 39. 10.1186/s13643-020-01542-z

Schmid, Simon; Song, You; Tollefsen, Knut Erik (2021). AOP Report: Inhibition of Chitin Synthase 1 Leading to Increased Mortality in Arthropods. Environmental Toxicology and Chemistry 40(8), 2112–2120. 10.1002/etc.5058

Schmid, Simon; Song, You; Tollefsen, Knut Erik (2022). Chitin synthase 1 inhibition leading to mortality. OECD Series on Adverse Outcome Pathways, No. 27. OECD Publishing, Paris. 10.1787/35cd5862-en

van de Schoot, Rens; de Bruin, Jonathan; Schram, Raoul; Zahedi, Parisa; de Boer, Jan; Weijdema, Felix et al. (2021). An open source machine learning framework for efficient and transparent systematic reviews. Nature Machine Intelligence 3(2), 125–133. 10.1038/s42256-020-00287-7

