## Supplementary Information for the EvidAOP Manuscript for "EvidAOP: a web-based tool for evidence assembly and weight-of-evidence assessment in adverse outcome pathway development"

Email: li.xie@niva.no


### Supplementary Table S1. Inventory of papers listed for the recommendation-selected full-text assessment

Supplementary Data S1 contains 33 PDF-filename entries from the supplied paper list. Each row retains the filename and the reference as supplied, with independently verified bibliographic fields recorded separately. Filename entries are not treated as unique publications. The inventory excludes the workbook's outdated relevance calls, criterion-support labels, confidence values and evidence interpretations. The screener-generated references remain unverified unless explicitly marked otherwise.

### Current screening results and source separation

Supplementary Data S2 reproduces the author's current top-five summary. Eleven completed KER–criterion streams contain five paper assessments each, giving 55 assignments. KER2 QU full-text screening was not performed because no papers were recommended for this criterion following abstract screening. These are assignments across recommendation streams, not 55 independent publications. The blank Yes cell for KER3 QU is represented as zero because all five assessments are Partial and none are No. Pass-matched confidence is retained as supplied and is distinct from overall KER WoE confidence. Main Figure 4 visualizes this current summary.

The older paper-detail workbook supplies paper identities only. Its screening columns were not used to replace, reconcile or reinterpret the current aggregate results. Current paper-level outcomes cannot be reconstructed from that workbook. Publication deduplication, exact recommendation ranks and updated source-level assessments require the corresponding current records.

### Examples of identifiable source literature

Arakane et al. (2005) examined distinct roles of TcCHS1 and TcCHS2 in epidermal cuticle and midgut peritrophic-matrix synthesis in Tribolium castaneum. This source illustrates why enzyme identity and tissue context matter when assessing evidence for a cuticular-chitin event. Its inclusion here does not assign a new screening call or confidence value. PMID: 16164601. DOI: 10.1111/j.1365-2583.2005.00576.x.

Dabrunz et al. (2011) examined biological surface coating and molting inhibition in Daphnia magna exposed to TiO2 nanoparticles. This source illustrates why molting inhibition should be distinguished from the premature-molting event specified in AOP360. Its inclusion here does not validate the historical extraction or assign a current criterion decision. PMID: 21647422. DOI: 10.1371/journal.pone.0020112.

### Inventory access

Supplementary Data S1: Supplementary_Data_S1_paper_inventory.csv. Fields include inventory record, PDF filename, reference as supplied, verified reference, verified PMID, verified DOI and verification status.

Supplementary Data S2: Supplementary_Data_S2_current_top5_summary.csv. Fields include KER, stream, paper count, Yes, Partial, No, pass-matched confidence and completion status.

The source inventory follows below for reading alongside Supplementary Data S1. References labelled unverified are retained for traceability and should be checked before use as manuscript citations.

| Record | PDF filename | Bibliographic reference |
| --- | --- | --- |
| S1-01 | 10.1128@EC.00203-06.pdf | Grabińska KA, Magnelli P, Robbins PW. Prenylation of Saccharomyces cerevisiae Chs4p affects chitin synthase III activity and chitin chain length. Eukaryot Cell. 2007;6(2):328-336. doi:10.1128/EC.00203-06. |
| S1-02 | AEM.02497-06.pdf | Hegedüs N, Sigl C, Zadra I, Pócsi I, Marx F. The antifungal protein AFP secreted by Aspergillus giganteus targets chitin synthesis in sensitive fungi. Appl Environ Microbiol. 2007;73(7):2128-2134. doi:10.1128/AEM.02409-06. |
| S1-03 | acs.est.6b03456.pdf | Not supplied |
| S1-04 | arakane2005.pdf | Arakane et al. (2005). The Tribolium chitin synthase genes TcCHS1 and TcCHS2 are specialized for synthesis of epidermal cuticle and midgut peritrophic matrix. Insect Molecular Biology 14(5), 453–463. |
| S1-05 | becker2011.pdf | Becker HF, Piffeteau A, Thellend A. Saccharomyces cerevisiae chitin biosynthesis activation by N-acetylchitooses depends on size and structure of chito-oligosaccharides. BMC Res Notes. 2011;4:454. doi:10.1186/1756-0500-4-454. |
| S1-06 | binks1993.pdf | Not supplied |

| Record | PDF filename | Bibliographic reference |
| --- | --- | --- |
| S1-07 | chaudhari2015.pdf | Chaudhari SS, Noh MY, Moussian B, Specht CA, Kramer KJ, Beeman RW, et al. Knickkopf and retroactive proteins are required for formation of laminar serosal procuticle during embryonic development of Tribolium castaneum. Insect Biochem Mol Biol. 2015;60:1-6. doi:10.1016/j.ibmb.2015.02.010. |
| S1-08 | chen2022.pdf | Chen W, Cao P, Liu Y, Yu A, Wang D, Chen L, et al. Structural basis for directional chitin biosynthesis. Nature. 2022;610(7931):402-408. doi:10.1038/s41586-022-05244-5 |
| S1-09 | coelho2006.pdf | Garcia ES, et al. Effects of azadirachtin A on the development, mortality, and metamorphosis of Lutzomyia longipalpis. J Med Entomol. 2006;43(2):NR. DOI: NR. |
| S1-10 | fphys-13-861620 (2).pdf | Mesquita, R.D., Vionette-Amaral, R.J., Lowenberger, C., Rivera-Pomar, R., Monteiro, F.A., Minx, P., et al. (2015). Genome of Rhodnius prolixus, an insect vector of Chagas disease, reveals unique adaptations to hematophagy and parasite infection. Proceedings of the National Academy of Sciences, 112(48), 14936-14941. DOI: 10.1073/pnas.1506226112 |
| S1-11 | j.1365-2958.2007.05588.x.pdf | Munro CA, Selvaggini S, de Bruijn I, Walker L, Lenardon MD, Gerssen B, et al. The PKC, HOG and Ca2+ signalling pathways co-ordinately regulate chitin synthesis in Candida albicans. Mol Microbiol. 2007;63(5):1399-1413. doi:10.1111/j.1365-2958.2007.05588.x. |
| S1-12 | jiang2021.pdf | Cacciari M. Names of Place: Confines. Revista de Letras. 2005;45(1):13-22. |
| S1-13 | journal.pone.0020112.pdf | Dabrunz et al. (2011). Biological Surface Coating and Molting Inhibition as Mechanisms of TiO2 Nanoparticle Toxicity in Daphnia magna. PLoS ONE 6(5), e20112. |
| S1-14 | kakkar2017.pdf | Kakkar G, Su NY, et al. Molt-inhibition and premature molting in Coptotermes formosanus workers exposed to noviflumuron bait. (Journal details NR in provided text). |
| S1-15 | kato2022.pdf | Kato K, Okamura K, Hiki K, Kintsu H, Nohara K, Yamagishi T, et al. Strain differences in chitin metabolism and sensitivity to a chitin synthesis inhibitor in Daphnia magna. Aquat Toxicol. 2022;243:106071. doi:10.1016/j.aquatox.2021.106071. |
| S1-16 | lee2018.pdf | Lee YS, Son J, Kim Y, Wee J, Lee SE, Cho K. Toxic effects of tebufenozide on the non-target soil collembolan Yuukianura szeptyckii: survival, reproduction, molting and proteomics. Environ Geochem Health. 2018. DOI:10.1007/s10653-018-0143-7. |
| S1-17 | lenaerts2017.pdf | Lenaerts C, Cools D, Verdonck R, Verbakel L, Vanden Broeck J, Marchal E. The ecdysis triggering hormone system is essential for successful moulting of a major hemimetabolous pest insect, Schistocerca gregaria. Sci Rep. 2017;7:46502. doi:10.1038/srep46502. |
| S1-18 | li2017.pdf | Chen J, et al. MicroRNA-2703 targeting chitin synthase A affects development and chitin biosynthesis in Nilaparvata lugens. (Article as provided; full citation details not available in retrieved passages). |

| Record | PDF filename | Bibliographic reference |
| --- | --- | --- |
| S1-19 | meng2002.pdf | Meng X, et al. The hugin gene of Drosophila encodes a neuropeptide precursor with homology to ecdysis-triggering hormone. Mechanisms of Development. 2002;117(1-2):5-13. |
| S1-20 | peng2021.pdf | Wang S, et al. Genome-wide identification and functional analysis of chitinase-like gene family in Bemisia tabaci. Insects. 2021;12(3):254. doi:10.3390/insects12030254 |
| S1-21 | s10653-018-0143-7.pdf | Kim, Y., et al. Toxic effects of tebufenozide on the non-target soil collembolan Yuukianura szeptyckii. Environ Geochem Health. DOI not reported in retrieved text. |
| S1-22 | shi2016.pdf | Kong et al. (2014) or similar; not fully cited in chunks |
| S1-23 | song2017.pdf | Song Y, Villeneuve DL, Toyota K, Iguchi T, Tollefsen KE. Ecdysone Receptor Agonism Leading to Lethal Molting Disruption in Arthropods: Review and Adverse Outcome Pathway Development. Environ Sci Technol. 2017;51(8):4142-4157. doi:10.1021/acs.est.7b00480. |
| S1-24 | sun2022.pdf | Sun L, Wang Z, Wu H, Liu P, Zou C, Xue X, et al. Bursicon receptor gene as a potential RNAi target to control Hyphantria cunea. Pest Manag Sci. 2022;78(4):1492-1499. doi:10.1002/ps.6767. |
| S1-25 | toxsci%2Fkfr154.pdf | Wang YH, Kwon G, Li H, LeBlanc GA. Tributyltin synergizes with 20-hydroxyecdysone to produce endocrine toxicity. Toxicol Sci. 2011;123(1):71-79. doi:10.1093/toxsci/kfr154. |
| S1-26 | wan2014.pdf | Wan PJ, Jia S, Li N, Fan JM, Li GQ. The putative Halloween gene phantom involved in ecdysteroidogenesis in the white-backed planthopper Sogatella furcifera. Gene. 2014;548(1):112-118. doi:10.1016/j.gene.2014.07.024. |
| S1-27 | wu2018.pdf | Wu JJ, Chen ZC, Wang YW, Fu KY, Guo WC, Li GQ. Silencing chitin deacetylase 2 impairs larval-pupal and pupal-adult molts in Leptinotarsa decemlineata. Insect Mol Biol. 2019;28(1):1-14. doi:10.1111/imb.12524. |
| S1-28 | xia2016.pdf | Xia WK, Shen XM, Ding TB, Niu JZ, Zhong R, Liao CY, et al. Functional analysis of a chitinase gene during the larval-nymph transition in Panonychus citri by RNA interference. Exp Appl Acarol. 2016;70(1):1-15. DOI: 10.1007/s10493-016-0063-0. |
| S1-29 | xu2010.pdf | Xu YB, Li HP, Zhang JB, Song B, Chen FF, Duan XJ, et al. Disruption of the chitin synthase gene CHS1 from Fusarium asiaticum results in an altered structure of cell walls and reduced virulence. Fungal Genet Biol. 2010;47(3):205-215. doi:10.1016/j.fgb.2009.11.006. |
| S1-30 | xu2017.pdf | Zhang Y, et al. Negative effects of novaluron ingestion on Leptinotarsa decemlineata larvae: chitin biosynthesis inhibition and developmental delay. (Journal details not available in provided text). |
| S1-31 | yang2019.pdf | Yang XS, Qiu Y, Liu XX, Yang Y, Zhou D, Shen B. Full-length cDNA cloning and biological function of chitin synthase B in Culex pipiens pallens. Parasit Vectors. 2019. DOI: NR. |

| Record | PDF filename | Bibliographic reference |
| --- | --- | --- |
| S1-32 | yang2021.pdf | Wang X, et al. Chitin synthase A is required for larval molting, pupation and adult eclosion in Culex pipiens pallens. Parasit Vectors. 2021;14:1-15. DOI: 10.1186/s13071-021-04741-2. |
| S1-33 | zhang2010.pdf | Zhang X, Zhang J, Zhu KY. Chitosan/double-stranded RNA nanoparticle-mediated RNA interference to silence chitin synthase genes through larval feeding in the African malaria mosquito (Anopheles gambiae). Insect Mol Biol. 19(5):683-693, 2010. DOI: 10.1111/j.1365-2583.2010.01029.x. |

### Supplementary Table S2. Updated event-linked search vocabulary

The exact updated vocabulary used for the KE retrieval rerun is provided in Supplementary Data S3. The table preserves all 35 terms, grouped by event, and summarizes their exported ai/manual source tags. These tags indicate origin, not independent validation. Term-order gaps and project event identifiers are retained unchanged in the CSV. Project identifiers are distinct from public AOP-Wiki numeric event IDs. The file contains no executed PubMed queries, taxonomic filters, search dates or model identifiers.

| Event | Retained terms | Origin tags |
| --- | --- | --- |
| MIE1 | chitin synthase 1; CHS1; chitin synthase inhibitor; chitin synthase; CHS-1; CHSA; chitin synthetase | 4 ai; 3 manual |
| KE1 | chitin content; chitin biosynthesis; cuticular chitin; chitin quantification; chitin thickness; chitin synthesis; exoskeleton; chitin deposition | 5 ai; 3 manual |
| KE2 | premature molting; premature ecdysis; molting frequency; molting rate; molting interval; ecdysis; molting disruption; molting; moulting; molting defect; molt failure; incomplete ecdysis; cuticle rupture; stuck in exuviae | 5 ai; 9 manual |
| AO1 | mortality; survival; death; lethality; lethal; larval mortality | 4 ai; 2 manual |

### Supplementary Table S3. Evidence supporting the official AOP360 relationship ratings

The official report assigned High biological plausibility (BP), Moderate empirical evidence (EE) and Low quantitative understanding (QU) to each of the three relationships (Schmid et al., 2022, printed pp. 35–36, 39–40 and 43). This table maps those decisions to the report's reasoning, selected study observations and remaining gaps. The complete seven-field version is provided as Supplementary Data S4. These are official relationship-level judgments, separate from current top-five screening calls, pass-matched confidence and earlier workbook syntheses. Essentiality is outside this three-criterion comparison.

Report rationale and gaps were checked against the local official PDF. Selected observations from Arakane et al. (2005), Zhang et al. (2010), Li et al. (2017), and Arakawa et al. (2008) were checked against their indexed abstracts or publisher abstracts. Other references named in the table are attributed to the report and were not independently reassessed here. These observations are not assigned to current individual-paper screening outcomes because the supplied current results are aggregate counts. Failure of ecdysis, cuticle defects and molting-stage mortality are retained as measured phenotypes; they do not independently demonstrate earlier-than-normal molting.

| Relationship | Criterion / rating | Evidence and rationale | Gap / report pages |
| --- | --- | --- | --- |
| KER1 | BP / High | CHS1 polymerizes cuticular chitin; its loss reduces the material produced. Arakane et al. (2005): CHS1 RNAi reduced whole-body chitin and disrupted molts; PMID 16164601. | Mechanistic foundation also draws on Merzendorfer and Zimoch (2003) and Merzendorfer (2006), reviews cited by the report. RNAi is not a direct enzyme-inhibition measurement. Report pp. 35. |
| KER1 | EE / Moderate | Chemical studies support CHS inhibition and chitin depletion; RNAi studies support the expected sequence. Zhang et al. (2010): CHS1 transcript abundance decreased 62.8% and chitin decreased 33.8% versus GFP-dsRNA controls; PMID 20629775. Li et al. (2017): CHSA-targeted feeding reduced chitin and produced lethal phenotypes; PMID 27885784. | The report cites enzyme assays (Cohen and Casida, 1982, 1990; Kuwano and Cohen, 1984; Zhang and Zhu, 2013) and separate chitin studies. Paired measurements supporting dose concordance are lacking. Report pp. 35. |
| KER1 | QU / Low | No established predictive function links CHS1 inhibition to cuticular chitin reduction. The quantitative RNAi example above measures transcript abundance and chitin, not graded inhibition of enzyme activity. | Paired enzyme-activity/chitin measurements across treatment levels and time are needed. The report cannot define an exact timescale. Report pp. 35–36. |
| KER2 | BP / High | The chitin–protein matrix provides integrity needed for muscular action and pressure-driven expansion during ecdysis. Arakawa et al. (2008): morphological examination showed failure to form a new cuticle in Polyoxin AL-exposed Spodoptera litura; DOI 10.1303/aez.2008.173. | Mechanical reasoning draws on Ayali (2009), Vincent and Wegst (2004), Clarke (1957), Lee (1961), Dall et al. (1978), deFur et al. (1985), and Muthukrishnan et al. (2012), as cited in the report. Report pp. 39. |
| KER2 | EE / Moderate | Chitin-depletion and molting-defect studies support the proposed sequence; paired dose-concordance evidence is limited. Arakane et al. (2005): reduced chitin accompanied disruption of larval–larval, larval–pupal and pupal–adult molts; PMID 16164601. | The report states that premature molting was generally mentioned rather than measured as a dedicated endpoint. Molting failure alone does not demonstrate earlier-than-normal timing. Report pp. 39. |
| KER2 | QU / Low | No established function predicts premature-molting incidence from the magnitude of chitin depletion. The report provides a qualitative sequence: the molting disturbance occurs at ecdysis after chitin depletion. | Same-group measurements of cuticular chitin and a defined molting phenotype across doses and times are needed to establish a threshold or probability function. Report pp. 39–40. |

| Relationship | Criterion / rating | Evidence and rationale | Gap / report pages |
| --- | --- | --- | --- |
| KER3 | BP / High | Unsuccessful ecdysis can compromise feeding or respiration; an immature cuticle can rupture or increase vulnerability to desiccation and pathogens. Arakawa et al. (2008) documented defective cuticle formation and mortality at molting. | The report draws on Camp et al. (2014), Song et al. (2017a,b), Merzendorfer et al. (2012), and cuticle-mechanics studies. These are possible routes to death, not causes verified in every experiment. Report pp. 43. |
| KER3 | EE / Moderate | Chemical and RNAi studies support molting-associated mortality, but paired measurements of the specified events across doses are limited. Arakawa et al. (2008): all larvae died at molting with dietary Polyoxin AL at 0.03% w/w in S. litura, 0.1% in Mythimna separata and 0.3% in Mamestra brassicae. Bombyx mori showed little effect at 0.3%. | Species and exposure conditions matter. The report also cites Tellam et al. (2000), Tellam and Eisemann (2000), and multiple RNAi studies. Independently measured premature-molting incidence linked to subsequent death remains insufficient. Report pp. 43. |
| KER3 | QU / Low | No established predictive relationship links premature-molting incidence or severity to mortality. The report places death after the molting disturbance but cannot define the interval. | An exposure LC50 relates concentration to mortality, not molting disturbance to mortality. Longitudinal tracking of defined molting defects and subsequent survival is needed. Report pp. 43. |

### References for Supplementary Table S3


Schmid, S.; Song, Y.; Tollefsen, K. E. (2022). Chitin synthase 1 inhibition leading to mortality. OECD Series on Adverse Outcome Pathways, No. 27. https://doi.org/10.1787/35cd5862-en

Arakane et al. (2005). The Tribolium chitin synthase genes TcCHS1 and TcCHS2 are specialized for synthesis of epidermal cuticle and midgut peritrophic matrix. PMID: 16164601. https://doi.org/10.1111/j.1365-2583.2005.00576.x

Zhang et al. (2010). Chitosan/double-stranded RNA nanoparticle-mediated RNA interference to silence chitin synthase genes through larval feeding in the African malaria mosquito (Anopheles gambiae). PMID: 20629775. https://doi.org/10.1111/j.1365-2583.2010.01029.x

Li et al. (2017). MicroRNA and dsRNA targeting chitin synthase A reveal a great potential for pest management of the hemipteran insect Nilaparvata lugens. PMID: 27885784. https://doi.org/10.1002/ps.4492

Arakawa, T.; Yukuhiro, F.; Noda, H. (2008). Insecticidal effect of a fungicide containing polyoxin B on the larvae of Bombyx mori (Lepidoptera: Bombycidae), Mamestra brassicae, Mythimna separata, and Spodoptera litura (Lepidoptera: Noctuidae). Applied Entomology and Zoology 43(2), 173-181. https://doi.org/10.1303/aez.2008.173
